# Integration of progenitor cortical cells in modular neural circuits *in vitro*

**DOI:** 10.64898/2026.12.04.770787

**Authors:** Arseniy Gladkov, Yana Pigareva, Vladimir Kolpakov, Maxim Zemlyanskov, Matvey Zaozerskiy, Mohamad Sawan, Hongyong Zhang, Victor Kazantsev, Irina Mukhina, Alexey Pimashkin

## Abstract

The development of functional neuronal networks from progenitor cells is influenced by intrinsic genetic programs and extrinsic chemical cues from the cellular microenvironment. Understanding how a pre-existing “mature” neuronal niche impacts the structural and functional integration of newly added neural progenitor cells (NPCs) is crucial for developmental neuroscience and regenerative strategies. We engineered unidirectionally connected subnetworks within a three-chamber microfluidic platform, comparing networks composed entirely of embryonic day 13 (E13) mouse cortical cells (E13E13E13) with those where E13 NPCs were seeded into a central chamber flanked by more mature neurons from E18 cortices (E18E13E18). Using immunocytochemistry, neurite growth analysis and long-term electrophysiological recordings with microelectrode arrays (MEA) over 35 days in vitro (DIV), we found that the mature E18-derived niche enhanced excitatory synapse density in E13-derived neurons. Furthermore, E18E13E18 networks exhibited higher stimulus-response efficiency and shorter latencies to maximum firing rates in bursts at later developmental stages (30-35 DIV). Our findings demonstrate that a pre-formed mature neuronal niche profoundly influences the development of integrated NPCs, promoting enhanced synaptogenesis, accelerating specific aspects of functional maturation, and improving the ability to respond to electrical stimuli in engineered neuronal networks. This highlights the critical role of the cellular microenvironment in shaping the functional integration of new neurons into existing circuits.

## Introduction

Neural progenitor cells (NPCs) are capable of differentiating into specific types of neurons and glial cells and appear to be the most effective for transplantation for recovery from brain damage [1, 2]. All types of neuronal and glial cells in the vertebrate brain, with the exception of microglia, arise during development from neuroepithelial cells, which are present in the early stages of embryogenesis in the form of the neural tube [3]. The functional maturation of neurons consists of intermediate phases of differentiation such as NPCs and immature neurons that are characterized by associated gene expression [4–6].

Transplantation of neural cells has made significant progress over the past decade due to advances in cellular technology and engineering, the development of adequate scaffolds for transplanted cells, and a better understanding of the fundamental processes of neuronal development and network formation [2]. The sources of transplanted cells can be allogeneic fetal tissue, embryonic stem cells (ESCs), induced pluripotent stem cells (iPSCs), and mesenchymal stem cells (MSCs) [7]. Functional improvements can result directly from the anatomical integration of grafts into the damaged area of the nervous system, as well as the production of chemical factors that induce endogenous recovery, increase the survival of nerve cells, prevent the formation of glial scars, and modulate the immune response, both by transplanted cells and indirectly through their expression in host cells [8]. In addition, grafts can establish connections with host cells and activate latent and silent pathways that exist in the brain [9]. Ectopic transplantation of fetal neurons has shown that functional outcomes can be improved without precise replacement of affected circuits in animal models of neurodegenerative diseases [10]. At present, it remains unclear to what extent the anatomical integration of grafts contributes to functional recovery [11].

Transplanted embryonic cortical neurons from E14 mice effectively restored specific anatomical patterns of subcortical projections and synapses after cortical damage [12]. Neurons differentiated *in vitro* from mouse ESCs have also been successfully transplanted after cortical damage in adult mice [13]. However, niche influences from the surrounding host tissue did not appear to be able to direct ESC-derived neurons to replace missing processes in a nonspecific manner. The identity of the graft and damaged cortex areas (visual and motor) had to match to ensure the successful restoration of cortical projections [13]. Human iPSC-derived cortical neuronal progenitors proliferated, survived, and generated mature neurons, maintaining the cortical phenotype observed *in vitro* and improving neurological outcomes after intracortical implantation in an immunocompromised rat stroke model [14]. Later, the formation of synaptic inputs from the brain to the implant was shown [15]. Successful anatomical and functional integration of transplanted neurons from iPSCs has been demonstrated in various brain regions, such as the striatum [16] and the neocortex [17, 18]. Human medial ganglionic eminence-type pallial interneurons (hMGE-pIN) were developed from a human embryonic stem cell (hESC) line as a potential cell therapy for chronic focal epilepsy. The process involved positively selecting ERBB4-expressing cells using magnetically activated cell sorting, followed by characterization and preclinical testing in an animal model [19]. In a recent study by Neurona Therapeutics, a San Francisco-based biotech company, inhibitory neurons derived from induced pluripotent stem cells (iPSCs) were transplanted into two patients with drug-resistant epilepsy. Both patients experienced a greater than 90% reduction in seizures [20]. These results highlight the successful anatomical and functional integration of implanted neurons with host cells at the single-cell level. Importantly, it appears that the type of neurons in the graft must precisely match those in the damaged area for optimal therapeutic outcomes.

To date, exogenous neuronal cell transplantation remains an experimental approach with relatively few clinical studies, most of which were not large enough to evaluate efficacy [7]. The fundamental problem in this field seems to be the immune response that occurs in the central nervous system [7]. In addition, there are concerns that the transplanted cells may function differently from host cells during development. In particular, it is unclear whether the lack of specific microenvironments, sensory inputs, and signaling circuits present in vivo results in any limitations on the maturation of neuronal networks *in vitro* [17].

Achieving the perfect reversal of central nervous system (CNS) damage or degenerative diseases, characterized by the loss of neuronal cells, necessitates both stopping the degeneration process and reconstructing the original circuitry [10]. Modern cellular technologies and methods for micromanipulating individual cells and their processes enable the construction of modular neural circuits with predefined connections [21–26]. Specifically, neural circuits composed of cell modules corresponding to different parts of the brain were cultured using microfluidic chips with two or more connected chambers with microchannels for axons [27–32]. Microfluidic chips facilitated the local addition of chemicals to one of the network modules [33, 34].

The impact of newly introduced cells on the activity of a pre-established network can be conveniently assessed *in vitro* using microelectrode arrays (MEAs). Previous research demonstrated that new adult rat NPCs restored superburst activity when introduced to pre-established rat primary neural networks cultured on MEAs [6]. Subsequent experiments with paired patch-clamp recordings confirmed the presence of synaptic connections between cells in the hippocampal culture and added fetal NPCs [35]. The addition of fetal NPCs led to significantly higher burst rate in spontaneous network activity [35]. The introduction of additional NPCs altered the internal dynamics of the pre-existing hippocampal network cultured on MEA and elicited more specific responses to two spatial patterns of electrical stimulation, thereby enhancing the network’s ability to differentiate between two different inputs [36]. In these studies, progenitor cells were directly added to cultures with pre-established neural networks. The architecture of the neural circuit and the location of integration of new cells in relation to the pre-established host circuit were not controlled. Currently, there is limited research on how new cells integrate into the specific structure of neural circuits. In particular, the question of how the integration of new cells into specific architecture of neural circuits influences their function, as well as the impact of the pre-established neural network niche on the development of integrated cells, remains poorly understood. To address this, we propose a model for the integration of progenitor cells into a simple neural circuit consisting of two directionally connected networks. We selected NPCs at the early stages of embryonic development. Based on published data, the developing mouse neocortex at the E13.5 stage comprised approximately 47.5% apical progenitor cells, 21% intermediate progenitor cells, 20% migrating neurons, 9% immature neurons, and 2.5% Cajal-Retzius cells, pericytes, and interneurons combined [5]. We chose the E13 mouse neocortex as a readily available source of progenitor cells for our model. Using microfluidic chips, progenitor cells were integrated into the region of axons connecting the two networks, allowing us to exclude the influence of integrating cells on internal connections in the network that served as the source of activity. Alternatively, E13 neocortical cells were plated simultaneously in the chips with the same structure, simulating the development of a series-connected circuit developing from similarly aged progenitor cells. In such an experimental model, we studied whether in a culture only from E13-derived progenitor cells a hierarchy of networks would be formed with the propagation of spontaneous and stimulus-induced activity between subnetworks.

Initially, we compared the percentage of the number of excitatory and inhibitory synapses in mature neuronal cultures on 20–21 DIV obtained from E13 and E18 mouse embryos in the model for the integration of progenitor cells. It was found that mature cultures developing from E18 had a greater number of excitatory synapses per µm2 of dendrite, compared to cultures from E13 on the same DIV. Also, the number of excitatory synapses was greater on the dendrites of E13-derived cells when the network had inputs of axons of E18-derived cells. Subsequently, we examined the spontaneous and electrically evoked activity of neural networks when progenitor cells were integrated into a neural circuit comprising two directionally connected networks. At late stages of development (DIV 30, 35), cultures obtained from the E13 cortex, developing in a niche of axons of cells obtained from E18, responded more often to electrical stimuli than cultures only from E13-derived progenitor cells, in addition, the maximum frequency of spikes in responses to stimuli achieved quickly in such cultures. The probability of bursts caused by a stimulus in chamber A to propagate into chamber B and those caused by a stimulus in chamber B to propagate into chamber C was greater in cultures with an axonal niche from cells derived from E18 on 35 DIV. At the same time, the probability of spontaneous bursts propagation between subnetworks did not differ at the later stages of cell culture development.

## Materials and methods

### Microfluidic device fabrication

Microstructured microfluidic chips were fabricated from polydimethylsiloxane (PDMS, Sylgard 184, USA), according to a template established in our prior research [37, 38]. Refer to these works for detailed information regarding chip fabrication procedures. The chip comprised three cell chambers (220 μm in height), designated as A, B, and C, tailored for neuronal cell culturing. These chambers were interconnected in a linear sequence through asymmetric microchannels (5.5 μm in height) intended for neurite growth (Figure 1(a)). The shape of the microchannels between chambers B and C had traps for neurites from chamber C to form a unidirectional connection. The microchannels between chambers A and B were without traps. The cells were planted in chamber B with a delay of several days, which was supposed to ensure the formation of a unidirectional connection [34, 39]. There were 16 microchannels between A and B chambers and between B and C chambers. The width of the cell chambers was 200 µm, and the length was about 4500 µm. Cell seeding wells were manually carved out using a blunt-tipped needle with an outer diameter of 1.8 mm.

**Fig 1.**
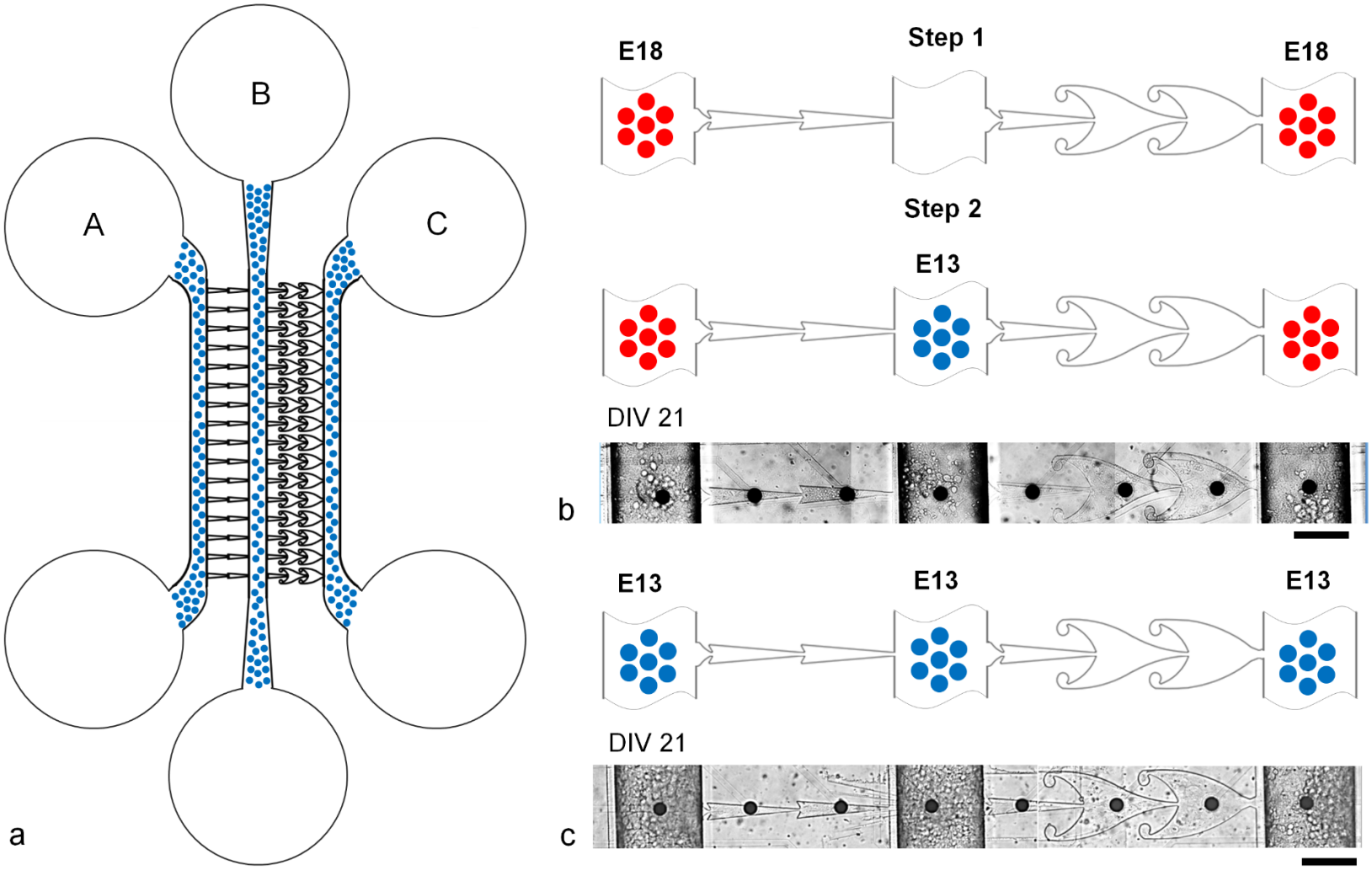
Culturing neuronal cells in a three-chamber microfluidic chip. **a** A schematic diagram of the microfluidic chip showing the cultured cells. **b** Top: A schematic representation of E18E13E18 cultures. Bottom: microphotographs of the cultures on 21 day *in vitro* (DIV). Scale bar: 100 μm. **c** Top: A schematic representation of E13E13E13 cultures. Bottom: microphotographs of the cultures on 21 DIV. Scale bar: 100 μm

For immunocytochemical studies, coverslips were coated with polyethyleneimine (PEI, 1 mg/mL, Sigma-Aldrich, P3143, USA) for 12 hours at 4°C. After rinsing with water and drying, the chips were attached to coverslips and then degassed under sterile conditions.

For the electrophysiological experiments, microfluidic chips were positioned on the surface of a planar microelectrode array (MEA) from Multichannel Systems, Germany. The MEA consisted of 59 electrodes, each with a diameter of 30 micrometers, arranged in an 8×8 grid with a distance of 200 micrometers between electrodes. One row of microelectrodes was situated within each cell chamber, with 5 electrodes in chamber A, 8 electrodes in chamber B, and 6 electrodes in chamber C. Additionally, electrodes were positioned within 8 microchannels of the chip, located in the central region of the wall separating the chambers (Figure 1(b, c)). Following degassing via vacuum, the chips mounted with MEA underwent sterilization using 70% ethanol. Subsequently, they were washed and coated with polyethyleneimine (PEI) for 12 hours at 4°C.

### Cell culturing

Cerebral cortices were extracted from C57BL/6 mouse embryos at embryonic days E18, when populations of both inhibitory and excitatory neurons of the lower and upper layers were detected, or E13, when predominantly progenitor cells were detected [5]. Tissue pieces were subjected to trypsin treatment (0.25%; Gibco™, 25200056, USA) for 20 minutes at 37°C. Culturing procedures were outlined previously [40]. In brief, cells were seeded in Neurobasal Plus medium supplemented with 2% B-27 Plus Supplement (Gibco™, A3653401, USA), 0.125% GlutaMAX Supplement (Gibco™, 35050061, USA), 5% fetal calf serum (Gibco™, A3160801, USA), and gentamicin 20 μg/ml (AppliChem, A1492, Germany). A volume of 4 µL of cell suspension with varying cell concentrations was loaded into the chip chambers to achieve densities of 7000 cells/mm2 or 2000 cells/mm2 for E18 or E13 cortices, respectively. Cells in the seeding well area were removed using a P10 pipette tip 1-2 hours post-culture preparation.

The following day, half of the culture medium was replaced with culturing medium comprising Neurobasal Plus medium supplemented with 2% B-27 Plus Supplement (Gibco™, A3653401, USA), 0.25% GlutaMAX Supplement (Gibco™, 35050061, USA), 0.4% fetal calf serum (Gibco™, A3160801, USA), and gentamicin 20 μg/ml (AppliChem, A1492, Germany). Cells were maintained under constant conditions of 37°C and 5% CO2 in a cell culture incubator (3552-2, SHEL LAB, USA). MEAs were consistently covered with PDMS lids to reduce osmotic drift in long-term cell cultures [41]. Half of the culture medium was replaced twice a week.

For experiments analyzing neurite growth along microchannels, cells were plated only in one chamber A, B or C.

For electrophysiological and immunocytochemical studies cells were plated in all three chambers. Experiments with the integration of progenitor cells had two-stage planting of cells in three-chamber chips. At the first stage, E18 neocortical cells were plated only into chambers A and C. At the second stage E13 neocortical cells were plated into the B chamber (Figure 1(b)). Such cultures were called E18E13E18 according to cell types in chambers A, B and C. Alternatively, E13 neocortical cells were plated in chambers A, B and C, simulating the development of unidirectionally connected subnetworks derived from progenitor cells of the same age (Figure 1(c)). Such cultures were called E13E13E13.

### Electrophysiology

Neuronal activity of cultured cells was recorded using a MEA120-2-Inv-BC multichannel registration system (Multichannel Systems, Germany). The raw data were obtained at a sampling rate of 20 kHz. The MEA with the chip and neuronal culture was taken out of the incubator and placed in the MEA connector, heated to 37°C. Additionally, the connector with the MEA was covered by a heating incubation chamber maintaining 5% CO2 and 95% air at 37°C to prevent medium pH shift, evaporation, and condensation on the PDMS lid during measurements. Before registration and stimulation sessions, the MEA was left in the connector for 20 minutes to stabilize activity after mechanical disturbance due to movement. Stimulation of the electrodes on the MEA was performed using the STG-4004 stimulator (Multichannel Systems, Germany). Each pulse was biphasic ±800 mV with a duration of 260 µs for each phase, positive first. Low-frequency stimulation consisted of 200 stimuli with 3-second interstimulus intervals, delivered sequentially through 2 electrodes in each chamber.

The spontaneous activity recordings for 10 minutes and low-frequency stimulation sessions were conducted on 15, 20, 25, 30, and 35 DIVs to monitor the development of network activity. Spike and burst detection methods were described in detail in a previous study [40]. All signal analysis and statistics were performed with custom-made software in MATLAB2013b (MathWorks, USA).

We estimated median values of spontaneous burst features separately for each subnetwork in chambers A, B, and C, as well as the probability of burst propagation (PP) between subnetworks in the chambers (PPAB and PPBC for the burst propagation from chamber A to chamber B and from chamber B to chamber C). PP was calculated as the number of propagated bursts normalized to the total burst number in the network considered as a source of activity [39].

Stimulus efficiency was calculated as the number of stimuli that evoked a network burst response in the interval of 10-300 ms after the stimulus. First, the total spiking rate [TSR(t)] was calculated as the total number of spikes from all electrodes within each 2 ms time bin during recording including spikes of spontaneous activity. Then, we defined the burst threshold TBurst = 2 × σTSR, where σTSR was SD of TSR(t). If TSR crossed the threshold in the interval 10-300 ms after the stimulus then it was defined as a bursting response. Additionally, it was considered that the stimulus did not cause a network burst response if it was less than 3 spikes.

We estimated the stimulus efficiency, as a fraction of network responses in chamber A relative to stimulus number delivered through the electrode in chamber A and for network responses in chamber B relative to stimulus number delivered through the electrode in chamber B.

Then we estimated the characteristics that indicate the efficiency of stimulus-induced network burst propagation between subnetworks. Probability of evoked burst propagation between subnetworks (EBPPAB and EBPPBC for the burst propagation from chamber A to chamber B and from chamber B to chamber C) was calculated as the percentage of stimuli that evoked a response in the stimulated subnetwork, which in turn evoked a response in the network of the lowest hierarchical level: responses in chamber B when chamber A is stimulated and responses in chamber C when chamber B is stimulated.

To estimate the time delay from input stimulus to maximum firing rate in the network response, we calculated the total spike rate (TSR) from all electrodes in the chamber in each 2 ms bin for 10–300 ms after the stimulus. The bin with the maximum value of the TSR was determined. Then, the median value of time intervals from the stimulus time to the bin with the maximum TSR was calculated for each culture, it was defined as Max delay. The A max delay indicator was calculated as the median time interval from the time of the stimulus to the bin with the maximum TSR in chamber A when stimulated through the electrode in chamber A. Similarly, B max delay was calculated for chamber B. A to B max delay was calculated as the median time interval from the time of the stimulus to the bin with the maximum TSR in chamber B when the network is stimulated through the electrode in chamber A. The B to C max delay indicator was calculated in the same way for the response in chamber C when stimulated through the electrode in chamber B.

### Neurite growth analysis

To analyze neurite growth dynamics in the microchannels, we used the ImageJ program to examine photographs of developing cultures. We measured the maximum distance that neurite shoots grew in the microchannels in all possible directions on 3 DIV. Then, we calculated the neurite growth rate per day for each microchannel. We analyzed 6-10 cultures (plated in individual chambers A, B, or C) derived from E18, and 6-7 cultures derived from E13. This included examining 40 to 65 microchannels for different growth directions. We excluded some microchannels from the analysis if the processes were not clearly distinguishable in the light microscope due to debris or inconsistencies in the thickness of the PDMS chip.

### Immunostaining

For immunocytochemical studies, the method of preparing the microfluidic chip was modified. Clean, sterile coverslips were pre-coated with PEI, washed with deionized water, and after drying, the chips were mounted. This allowed for the removal of the chips from the coverslips after culturing the cells, providing access to the neurites in the microchannels and cell bodies for staining without disturbing the integrity of the processes. On 21 DIV, nerve cell cultures were collected for immunocytological examination.

Culture medium was first washed with warm (37 °C) PBS three times. Then, cells were fixed with warm (37 °C) freshly prepared 4% paraformaldehyde (141451.1211, AppliChem, Germany) for 15 min at room temperature and then washed with PBS three times for 5 min. Cells were permeabilized with 0.1% Triton (X-100, Sigma-Aldrich, Germany) in PBS with 2% BSA (Bovine Serum Albumin) for 20 min and then washed with PBS three times for 5 min.

To assess excitatory and inhibitory synapses in mature neuronal culture, the primary antibodies were anti-vesicular glutamate transporter 1 (VGLUT1) rabbit IgG (Abcam, ab180188, UK), anti-GABA transporter (VGAT) mouse IgG, (Abcam, ab211534, UK) and anti-microtubule associated protein 2 (MAP2) chicken IgG (Abcam, ab5392, UK), respectively. The secondary antibodies were goat Alexa Fluor 488-labeled anti-rabbit IgG (Abcam, ab150077, UK), goat Alexa Fluor 647-labeled anti-mouse IgG (Abcam, ab150115, UK), goat Alexa Fluor 555-labeled anti-chicken (Abcam, ab150170, UK) for VGLUT1, VGAT and MAP2 respectively.

Cells were incubated with primary antibodies at room temperature for 2 h and then washed with PBS buffer three times for 5 min. Cells were incubated in the dark with secondary antibodies at room temperature for 1 h and then washed with PBS twice and with deionized water to remove salt. After that, the cells were fixed in a mounting medium with DAPI (Abcam, ab104139, UK).

Fluorescence images of presynaptic terminals were acquired using a confocal laser-scanning microscope (Zeiss LSM 800, Jena, Germany) through Alpha Plan-Apochromat 63×/1.46 Oil Corr M27 objective. Image size was 1024×1024 pixels of 101.41×101.41 μm fields of view. Images were taken with a 3.15 µm pinhole. Z-stacks reached 13-15 slices (2.04-2.38 µm).

To analyze the number of excitatory and inhibitory terminals in cultured neocortical cells, we manually counted the number of VGLUT1 puncta and VGAT puncta per µm^2^ area of MAP2-immunopositive dendrites using the ZEN program (ZEN 3.1, Zeiss, Germany). In each chamber, 5 sections of dendrites with a length of 9–120 µm were selected for counting in E13E13E13 networks (4 cultures, 20 sections of dendrites in total). We selected 30 dendritic sections in chambers A and C (6 cultures), and 45 dendritic sections in chamber B (9 cultures) when progenitor cells were added to the existing network (E18E13E18).

### Statistical Analysis

Statistical analysis was performed using the Mann-Whitney test for pairwise comparisons, Bonferroni correction was used for multiple comparisons. Kruskal-Wallis One Way Analysis of Variance on Ranks with Dann correction to compare synapse density in three chambers. Data are presented as median ± median absolute deviation. The significance level was set at *p<0.05; **p<0.01; *** p < 0.001.

## Results

### In vitro development of neocortical cells from E13.5 and E18.5 mouse embryos

To determine whether the presence of mature neurons affects the structure of the neural network derived from the neuronal progenitor cells (NPCs), we analyze the density of excitatory and inhibitory synapses in E18E13E18 and E13E13E13 cultures, an immunocytochemical staining with VGLUT1, VGAT and MAP antibodies was performed on 21 DIV. Representative images of dendrites and presynaptic terminals are shown in Figure 2(a). We observed a significantly higher density of VGLUT1 punctas on dendrites in each chamber of E18E13E18 cultures than in E13E13E13 cultures (Mann-Whitney test, p<0,05, Figure 2(b)). The VGAT puncta density in both types of cultures was comparable in chambers A and B. But in chamber C the number of VGAT punctas was higher in E18E13E18 cultures (Mann-Whitney test, p<0,05) (Figure 2(c)).

**Fig 2.**
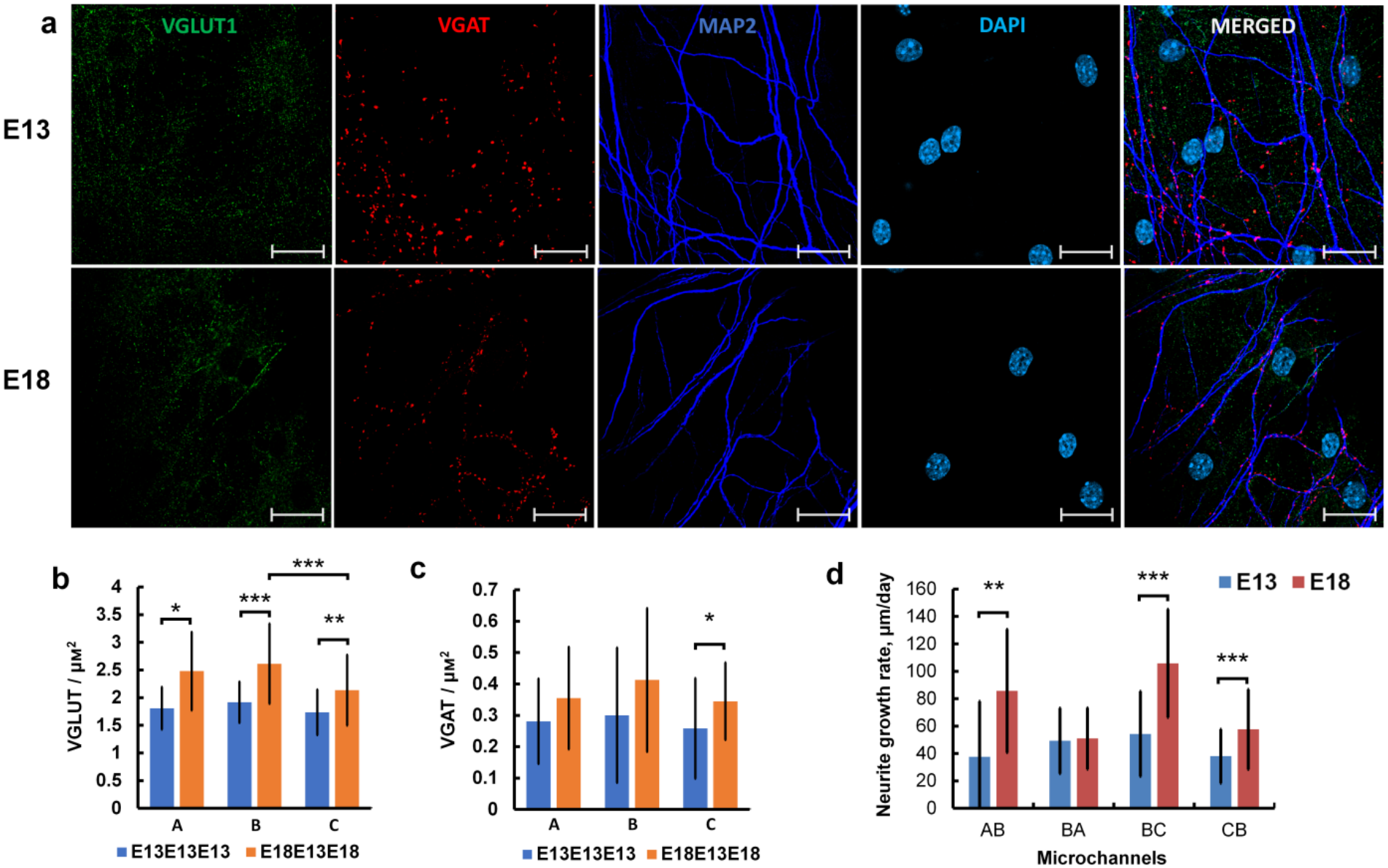
Staining of excitatory and inhibitory synapses of cerebral cortex cells on 21 DIV **a**,**b** Representative micrographs showing the merging of the four fluorescence images of MAP2 (blue), VGluT1 (green), VGAT (red), and DAPI (sky blue) in E18-derived networks (right) and E13-derived networks (left) in chamber A in E18E13E18 and E13E13E13 cultures, respectively. Comparison of synapse density by counting VGLUT+ **(c)** and VGAT+ **(d)** punctas in E18E13E18 and E13E13E13 cultures. Median ± m.a.d., Mann–Whitney test, Kruskal-Wallis One Way Analysis of Variance on Ranks with Dann correction for synapse density comparison in three chambers; *p<0,05; **p<0,01; *** p < 0.001. **e** Neurite growth of E13-derived (blue) and E18-derived (red) mouse neocortical cells on day 3 of *in vitro* development in microchannels of a microfluidic chip. AB BA BC CB indicate sequentially the chamber in which the cells were cultured and the chamber into which the processes grew. Median ± m.a.d., Mann-Whitney test

### Neurite growth analysis

Comparison of neurite growth in the microchannels showed that neurites of E18-derived neurons generally grow faster than neurites of E13-derived neurons (Figure 2(d)). Thus, in the direction from A to B chamber and from B to C chamber, neurites of E18 grew twice as fast as neurites of E13. The growth rate of neurites of E18 from chamber C to B in microchannels containing traps for axons was also greater than that of E13 neurites. No difference in growth rate was found only for neurite growth from chamber B to chamber A.

### Spontaneous network activity

Next, we estimated the indicators of spontaneous network activity of neocortical cells during development in two network types separately for each chamber. In the chamber A subnetwork develops without inputs from other subnetworks. At the early stage of development (15 DIV), the burst frequency in chamber A was significantly higher in the E18-derived networks (Figure 3(a)), that may be caused by different delays in maturation of E13 and E18 cortical cells *in vitro*. Since 20 DIV, the burst frequency was compared for both networks.

**Fig 3.**
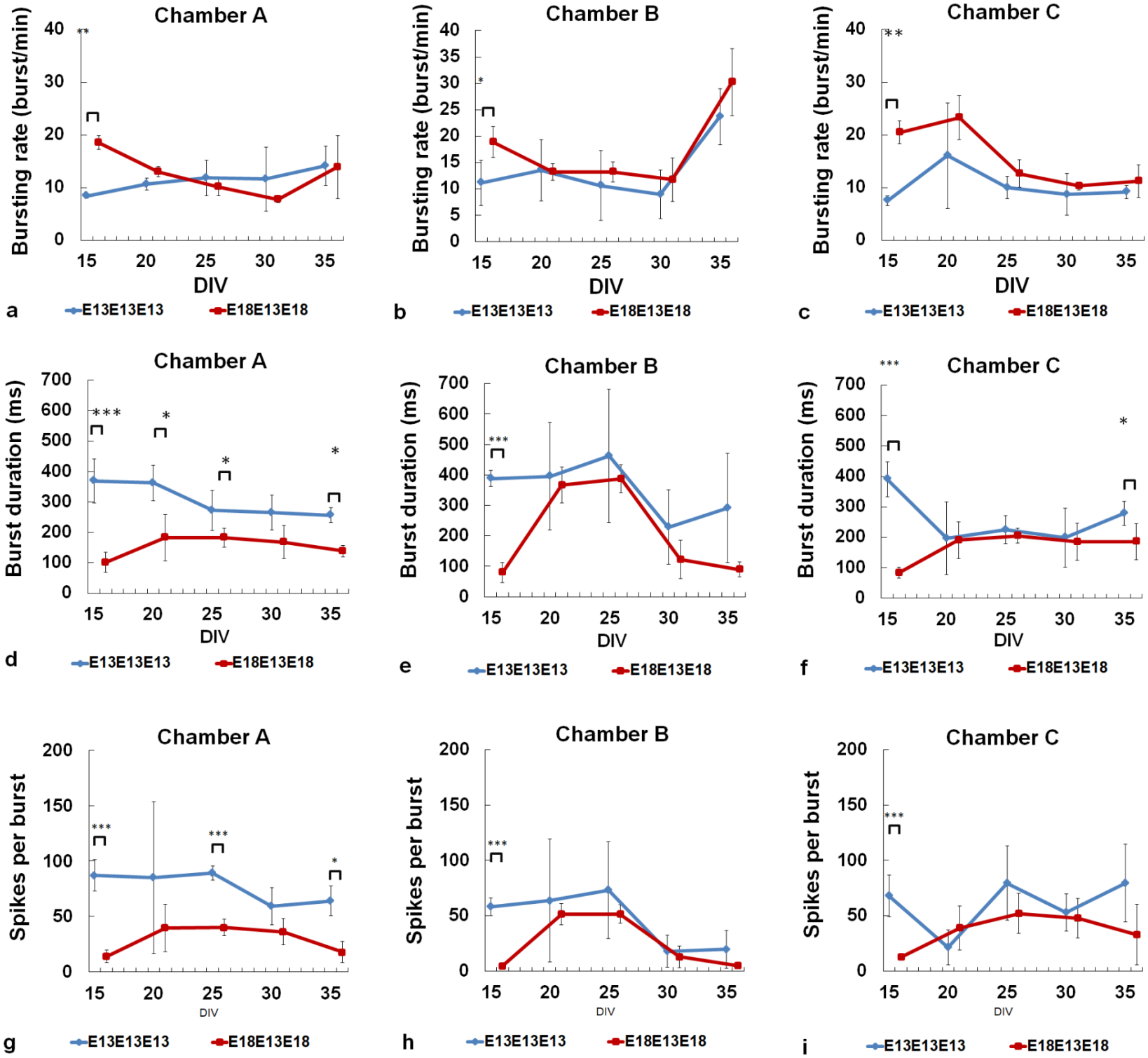
Spontaneous activity of cortical NPC developed in microfluidic chips in two model systems: E13E13E13 - E13 cortical cells cultured in all three chambers A B and C; E18E13E18 - E18 cortical cells cultured in chambers A and C, E13 cortical cells were added to chamber B with an E18 axon niche two days after E18 cells. **a**,**b**,**c** Bursting rate in chambers A, B and C, respectively. **d**,**e**,**f** Burst duration in chambers A, B and C, respectively. **g**,**h**,**i** Number of spikes per burt in chambers A, B and C, respectively. Median ± m.a.d., n = 7 E18E13E18 cultures, n = 5 E13E13E13 cultures, Mann–Whitney test, p<0,05; *** p < 0.001

In the E18E13E18 the E13-derived cells developed under the influence of the niche of E18-derived cells due to the common neurobasal medium and axonal inputs from the chamber A subnetwork. The bursting rate was higher in the chambers B and C of E18E13E18 neural networks on 15 DIV (Figure 3(b, c)) but not the later DIV. The bursting rate of E13-derived subnetworks reached the level of E18-derived subnetworks with a delay of about 5 days, both with and without input signals from another subnetwork.

The burst duration of the chamber A subnetworks was significantly longer in the E13E13E13 networks on all DIVs except 30 DIV (Figure 3(d)). The number of spikes per burst was greater in the E13-derived subnetwork on 15, 25 and 35 DIV (Figure 3(g)). In chamber B the burst duration and the number of spikes per burst were greater in E13E13E13 networks on 15 DIV (Figure 3(e) and 3(h)) and did not differ since 20 DIV. In the chamber C, the burst duration and the spike number per burst were greater on 15 DIV and the burst duration was longer on 35 DIV in E13E13E13 networks (Figure 3(f) and 3(i)). Spontaneous burst characteristics of subnetworks B and C receiving input signals mainly were not different between E18E13E18 and E13E13E13 cultures since 20 DIV. In the E13- and E18-derived subnetworks developed without input activity in the chamber A, characteristics of spontaneous activity were different both on early and late days *in vitro*.

Indicators of spontaneous activity: bursting rate, burst duration, and spikes per burst did not differ between chambers in networks with one cell type (E13E13E13). In E18E13E18 networks, the Bursting rate of E13-derived subnetworks was higher only on 35 DIV and only compared with E18-derived subnetworks in chamber C (Figure 4(a)). The burst duration of E13-derived subnetworks was longer than in E18-derived subnetworks on 20 DIV compared with subnetworks in chamber C and on 25 DIV compared with subnetworks both in chamber A and C (Figure 4(b)). On later days of development, the burst duration was similar to the E18-derived subnetworks. The number of spikes per burst in subnetworks derived from E13 cortex was less than in E18-derived subnetworks on 15 DIV and 30 DIV compared with subnetworks in chamber C and on 35 DIV compared with subnetworks both in chamber A and C (Figure 4(c)). Thus, in subnetworks derived from the E13 cortical cells connected in a unidirectional chain, input signals did not lead to significant changes in burst activity in the networks receiving these signals. The indicators of spontaneous activity of E13-derived subnetworks differed significantly from the corresponding indicators of connected E18-derived subnetworks for certain periods or days of culture development.

**Fig 4.**
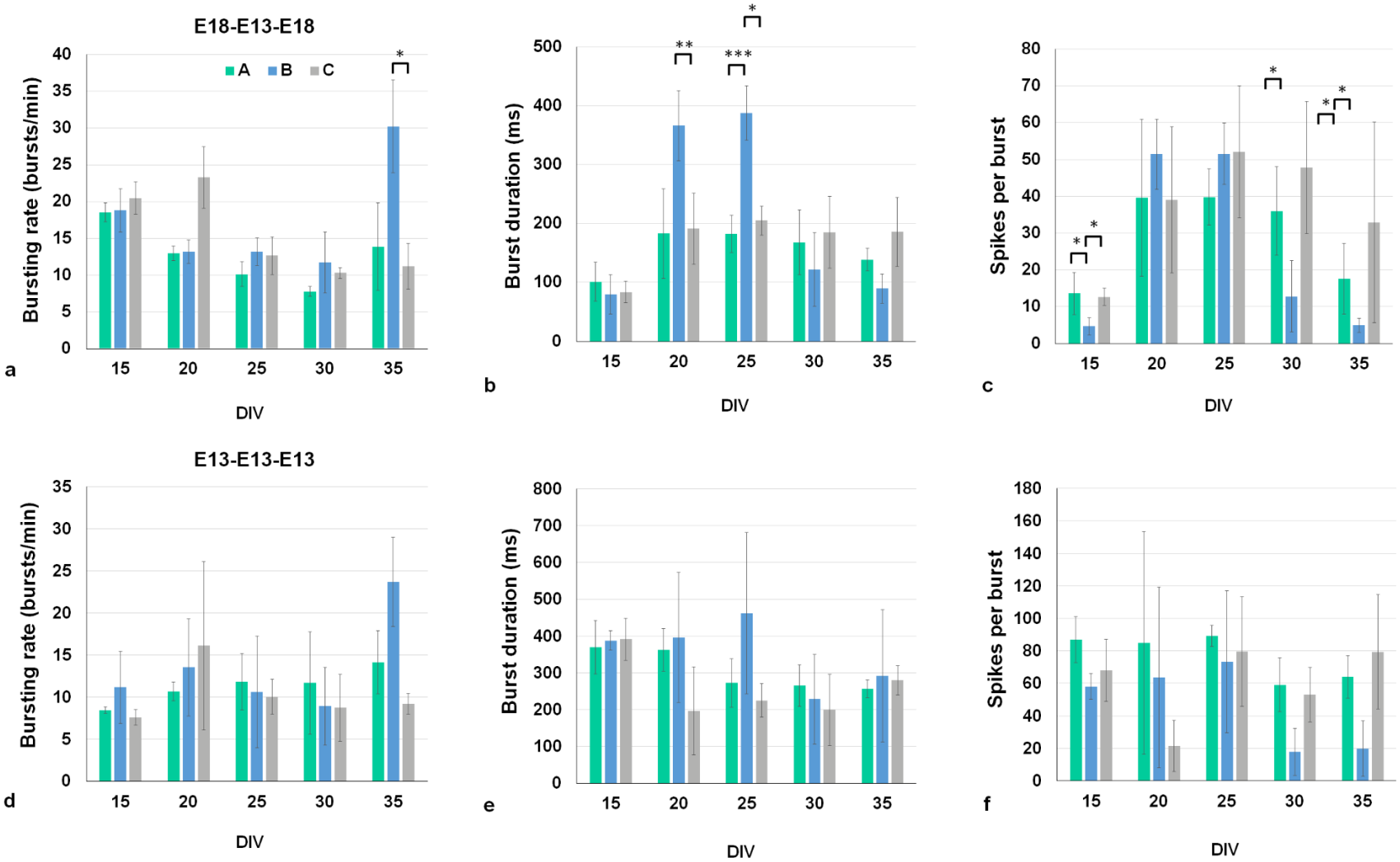
Comparison of spontaneous burst activity characteristics in unidirectionally connected neural networks of E13 and E18 cells in microfluidic chips. Two model systems were analyzed: 1. E13E13E13: E13 cortical cells cultured in all three chambers (A, B, and C); 2. E18E13E18: E18 cortical cells cultured in chambers A and C, with E13 cortical cells added to chamber B to create an E18 axon niche. **a** Bursting rate, **b** Burst duration, **c** Number of spikes per burst in chambers A, B and C in the model system: E18E13E18 (top) and E13E13E13 (bottom). Median ± m.a.d., n = 7 E18E13E18 cultures, n = 5 E13E13E13 cultures, Mann–Whitney test with Bonferroni correction, *p<0,05; **p<0,01; *** p < 0.001

### Propagation of spontaneous and stimulus induced activity between subnetworks

First, the connection effectiveness between subnetworks was estimated by calculating spontaneous burst propagation probability (PP, see methods) during network development. Due to the directional connection between subnetworks, we only considered propagation from chamber A to B and from chamber B to C. Mainly the PPAB did not differ during network development except 20 DIV when PPAB was greater for E18-E13 subnetworks. PPBC was similar to E13-E18 and E13-E13 subnetworks on all DIVs (Figure 5(a)). Thus, the connection effectiveness was comparable for both types of networks.

**Fig 5.**
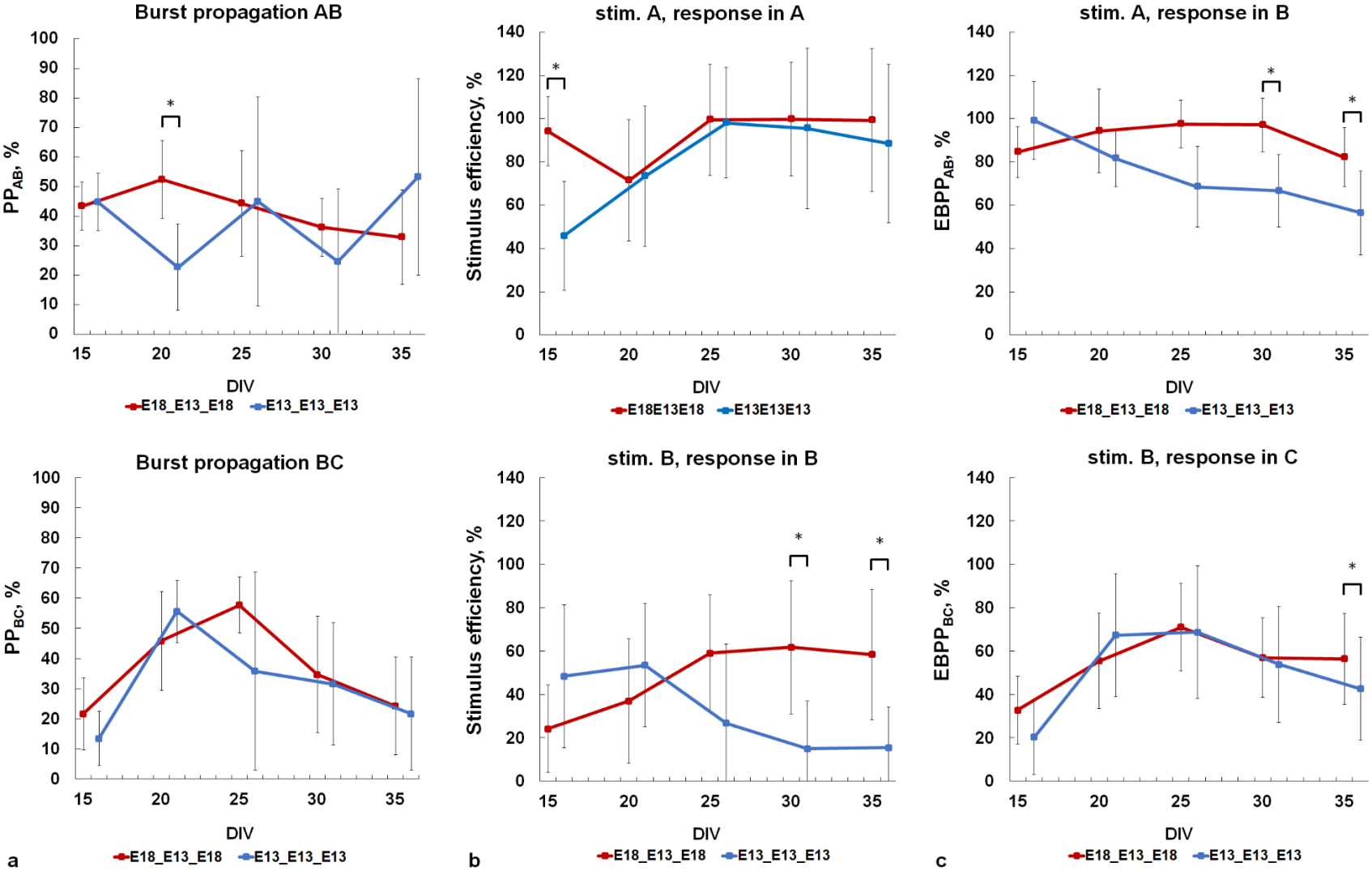
Comparison of spontaneous burst activity characteristics in unidirectionally connected neural networks of E13 and E18 cells in microfluidic chips. Two model systems were analyzed: 1. E13E13E13: E13 cortical cells cultured in all three chambers (A, B, and C); 2. E18E13E18: E18 cortical cells cultured in chambers A and C, with E13 cortical cells added to chamber B to create an E18 axon niche. **a** Bursting rate, **b** Burst duration, **c** Number of spikes per burst in chambers A, B and C in the model system: E18E13E18 (top) and E13E13E13 (bottom). Median ± m.a.d., n = 7 E18E13E18 cultures, n = 5 E13E13E13 cultures, Mann–Whitney test with Bonferroni correction, *p<0,05; **p<0,01; *** p < 0.001

Next, the ability of neural networks to induce the network burst in response to electrical stimulation was assessed. Stimulus efficiency was estimated when stimulation was delivered through the electrode in chamber A for network responses in chamber A and chamber B, and when stimulation was delivered through the electrode in chamber B for network responses in chamber B and chamber C. Stimulus efficiency was greater in E18-derived networks than in E13-derived networks in Chamber A when stimulating Chamber A only on 15 DIV (Figure 5(b, top)). At a later stage of development, no differences were observed. Stimulus efficiency in Chamber B upon Chamber B stimulation did not differ between E18E13E18 and E13E13E13 networks at early stages of development (Figure 5(b, bottom)). On 30 and 35 DIVs the stimulus efficiency was greater in the E18E13E18 networks.

Then we compare the efficiency of propagation of stimulus-evoked network burst activity between chambers A and B and between chambers B and C. The probability of evoked burst propagation from subnetwork in the chambers A to chamber B (EBPPAB) was larger in E18E13E18 networks on 30 and 35 DIV (Figure 5(c)). Note that this result is consistent with the results for Stimulus efficiency in chamber B when stimulating chamber B. This suggests a possible influence of the niche of mutual neurons on the efficiency of network burst response on late DIVs. The probability of evoked burst propagation from subnetwork in the chambers B to chamber C (EBPPBC) did not differ for the both networks during development with the exception of 35 DIV.

We estimated the dynamics of the increase in the frequency of spikes during a network burst evoked by an electrical stimulus. The time delay to the maximum spike frequency was defined as Max delay (see methods). The maximum spike frequency reflected the maximum level of involvement of neurons in the network response. Examples of responses to stimuli and Max delay for cultures E18E13E18 and E13E13E13 are shown in Figure 6(a).

**Fig 6.**
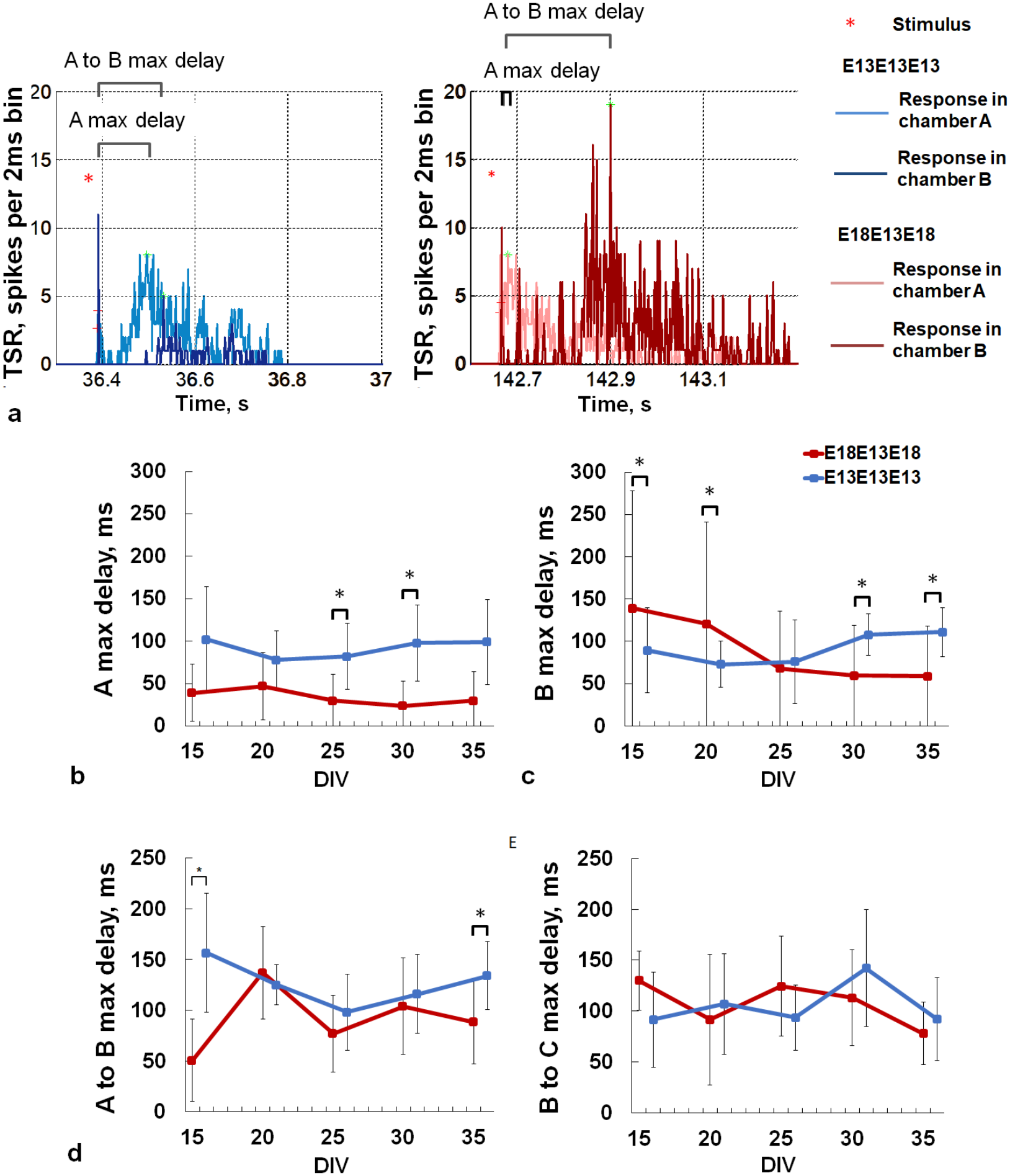
Time delay from input electrical stimulus to maximum firing rate in the network response. **a** Total spike rate (TSR, see methodes) of a representative network response to an electrical stimulus through an electrode in chamber A in E13E13E13 culture (left) and E18E13E18 culture (right). **b** A max delay. **c** B max delay. **d** A to B max delay. **e** B to C max delay during culture development (see methods). Median ± m.a.d., n = 7 E18E13E18 cultures, n = 5 E13E13E13 cultures, Mann–Whitney test, *p<0,05

The spike frequency reached a maximum faster in the E13-derived subnetwork than in the E18-derived subnetwork on 25 and 30 DIV in chamber A (Figure 6(b)). The Max delay was longer for the E18E13E18 network than for E13E13E13 network in chamber B on 15 and 20 DIV and shorter on 30 and 35 DIV (Figure 6(c)). This change on later stages of development could be the result of the influence of the E18-derived mature neurons niche, which were characterized by shorter delays in the maximum response compared to networks derived from progenitor cells.

The Max delay of response in chamber B to chamber A stimulation was longer in E13E13E13 networks only on 15 and 35 DIV (Figure 6(d)). The Max delay of response in chamber C to chamber B stimulation did not differ between E18E13E18 and E13E13E13 networks (Figure 6(e)). It seems that the complex dynamics of sequential activation of neurons during the propagation of a network burst throughout subnetworks could lead to smoothing out differences of the excitability of networks of different types of cells.

## Discussion

We investigated the development of cultured three-layered unidirectional neural circuits composed solely of cortical neurons derived from E13 neural progenitor cells (NPCs) and circuits integrating E13 NPCs with neurons derived from E18. We hypothesized that the presence of a more mature neuronal niche, provided by E18-derived neurons, would enhance the maturation of E13 NPCs. Niche effects could be mediated both by electrical activity and by specific factors secreted by mature neurons, including factors released specifically from the distal axons projecting into the adjacent chamber of the microfluidic chip [42, 43].

First, we assessed the density of excitatory and inhibitory synapses on dendrites at day 21, when mature network activity is typically observed in E18 cultures [44, 45]. On this day, E13 cultures exhibited fewer excitatory synapses than E18 cultures, indicating that neural networks derived from more mature cells develop a greater number of excitatory synapses. Since spontaneous bursting activity depends on network interactions, alterations in the excitation-inhibition balance led to changes in burst dynamics, including duration and spike count per burst [46–49]. Consequently, we expected that spontaneous and evoked activity in E13-derived networks would differ from that in E18-derived networks.

In subnetworks without inputs, the number of spikes per burst and burst duration in spontaneous activity were greater in E13-derived cultures than in E18-derived cultures until day 35. This suggests that progenitor-derived cultures required an extended period to reach a developmental level comparable to E18-derived cultures. Further supporting this, the delay in reaching the maximum firing rate in response to stimuli was longer in E13-derived subnetworks at 25 and 30 days. These findings align with prior studies showing that spontaneous bursts in embryonic stem cell-derived networks were significantly longer than in postnatal (P0-P2) rat hippocampal networks after 21 DIV [50].

However, by 20 DIV, the frequency of spontaneous bursts and the probability of stimulus-evoked responses no longer differed between E13- and E18-derived subnetworks in chamber A. Early differences at day 15 may reflect ongoing differentiation and maturation of E13-derived neurons. We previously confirmed that at the chosen cell densities, the number of NeuN-positive neurons was comparable between E13 and E18 cultures by 20 DIV [39]. At day 15, E13 cultures likely contained fewer mature neurons than E18 cultures.

Despite differences in some spontaneous activity characteristics, E13-derived cells in E18-E13 integrated cultures formed hierarchical networks with burst propagation probabilities between neuronal modules similar to those in E18-only networks [51]. No significant differences were observed between E13-only (E13E13E13) and E18-E13 (E18E13E18) cultures.

Starting from 20 DIV, spontaneous activity metrics in lower-level subnetworks (chamber B with E13-derived cells and chamber C with different cell types: E18- or E13-derived) were similar between E13E13E13 and E18E13E18 cultures. The lack of differences may stem from higher variability in burst size and duration in cultures receiving inputs from higher-level networks.

While spontaneous activity was similar in such subnetworks, evoked activity showed notable differences. E13-derived networks in chamber B exhibited higher stimulus efficiency when receiving inputs from E18-derived networks compared to inputs from E13-derived networks. The shorter delay to maximum spike frequency and greater excitability in E13 networks with E18 inputs correlated with their higher excitatory synapse density at 21 DIV. Thus, inputs from mature E18-derived networks appear to enhance the excitability of E13-derived networks.

The maturation of synaptic structures in brain cell cultures is a prolonged process [52]. Multiple synapses [53] and sparse spiny apparatus elements were only detectable from 21 DIV in hippocampal cultures from mice embryos just before birth [45, 52]. The fewer stimulus responses and longer delays in E13-only networks may reflect less developed synaptic structures and fewer postsynaptic receptors even after a month in culture.

The divergence in evoked but not spontaneous activity patterns at later stages parallels findings in the larval zebrafish tectum, where evoked and spontaneous coactivity patterns geometrically diverged during development [54]. Prior work also highlights stimulus response characteristics as sensitive indicators of cortical network plasticity *in vitro* [55–56].

Previous studies demonstrate that NPCs from iPSCs, ESCs, or fetal tissue integrate into host networks, forming functional synapses and transmitting activity both *in vivo* and *in vitro* [12, 13, 15, 18]. Adding NPCs to primary cultures alters spontaneous activity dynamics and stimulus selectivity [36]. Here, we explored how progenitor cell integration enables signal propagation between neuronal modules. For the first time, we analyzed the spontaneous and evoked activity dynamics of an NPC-derived subnetwork physically segregated from host cell bodies over a month in culture.

Our results underscore the critical role of mature neuronal niches in NPC network development *in vitro*. These insights may advance brain-on-a-chip devices, high-throughput drug screening models, and transplantation strategies for brain injuries and functional disorders.

## Acknowledgments

We acknowledge Grigory V. Osipov (Department of Control Theory and System Dynamics, UNN) for providing the multichannel recording and stimulation device.

## Ethics approval

All experimental protocols were conducted following Protocol #59 (dated 2 December 2022) approved by the Bioethics Committee of the National Research Lobachevsky State University of Nizhny Novgorod (Russia).

## Author Contributions

All authors contributed to the study conception and design. Material preparation, data collection and analysis were performed by Arseniy Gladkov, Vladimir Kolpakov, Yana Pigareva, Maxim Zemlyanskov, Matvey Zaozerskiy and Alexey Pimashkin. The first draft of the manuscript was written by Arseniy Gladkov, Vladimir Kolpakov, Yana Pigareva, Victor Kazantsev, Irina Mukhina, Alexey Pimashkin and all authors commented on previous versions of the manuscript. All authors read and approved the final manuscript.

## Data Availability Statement

The data presented in this study are available on request from the corresponding author.

